# Single-Nucleus Transcriptomics of Archival Osteosarcoma Reveals Conserved Cell States and Genomic Alterations

**DOI:** 10.64898/2026.12.03.768716

**Authors:** Danh D. Truong, Clement Agyemang, Kevin A. Murgas, Davis Ingram, Alexander J. Lazar, Valerae O. Lewis, Joseph Ludwig

## Abstract

Osteosarcoma comprises a heterogeneous group of primary bone sarcomas characterized by diverse histologic and molecular phenotypes that are not fully captured by bulk sequencing approaches. Single-cell and single-nucleus transcriptomic studies have improved the resolution of tumor heterogeneity; however, their application to rare osteosarcoma subtypes is limited by the difficulty of prospectively collecting fresh tissue specimens. To overcome this challenge, we evaluated whether archival formalin-fixed paraffin-embedded (FFPE) tissue could be used for single-nucleus RNA sequencing (snRNA-seq) using the Flex Fixed RNA Profiling (FRP) assay from the 10x Genomics Chromium platform. Matched FFPE and Fixed-Frozen specimens from four osteosarcomas representing osteoblastic, chondroblastic, periosteal, and dedifferentiated low-grade subtypes were profiled and compared. Although FFPE samples yielded fewer nuclei and exhibited lower transcript complexity than matched Fixed-Frozen samples, likely due to RNA degradation and differences in tissue input, they retained the major transcriptional programs and cellular states characteristic of each subtype. Integrated analyses identified osteoblastic, chondroblastic, fibroblastic, periosteal, smooth muscle-like, mesenchymal stem cell-like, and dedifferentiated tumor populations, with strong concordance between matched FFPE and Fixed-Frozen specimens at both the transcriptomic and inferred copy-number levels. Gene expression signatures characteristic of each subtype were preserved across preservation methods, while copy-number analysis using inferCNV and CopyKAT identified recurrent genomic alterations typical of osteosarcoma. Collectively, these findings demonstrate that FRP reliably captures the major biological features of osteosarcoma and provides a practical approach for retrospective single-cell studies of rare sarcoma subtypes using routinely archived clinical specimens.

**Highlights:**

- FFPE nuclei yield fewer UMIs and genes per nucleus but reliably preserve osteosarcoma cell identities and copy-number profiles.
- FFPE introduces a technical bias against long, GC-rich transcripts.
- FFPE preserves clinically relevant genomic alterations and enables study of rare osteosarcoma subtypes.

## Introduction

Osteosarcoma (OS), a heterogeneous group of bone sarcomas, can be classified into multiple histologic subtypes, including osteoblastic, chondroblastic, fibroblastic, periosteal, parosteal, small-cell, and low-grade variants^1^. While histopathological classification provides important diagnostic information, it does not fully capture the underlying cellular and molecular heterogeneity of these tumors. This molecular heterogeneity cannot be fully resolved with bulk transcriptomics, which averages signals across diverse cell populations and thus fails to capture the distinct malignant cell states, differentiation trajectories, and tumor microenvironmental interactions that often contribute to disease behavior.

Recent advances in single-cell and single-nucleus RNA sequencing (scRNA-seq/snRNA-seq) have enabled high-resolution characterization of osteosarcoma cell states and revealed substantial intratumoral heterogeneity, lineage plasticity, and evolutionary dynamics^2,3^. Several atlases have been generated from fresh and frozen tissue of high-grade osteosarcoma in human and canine patients^4–7^. Still, there has been inadequate representation of less common subtypes of osteosarcoma^8^. This limitation restricts opportunities to define subtype-specific biology, identify clinically actionable biomarkers, and understand the molecular mechanisms underlying disease progression and treatment resistance.

The 10x Genomics Chromium platform and Flex Fixed RNA Profiling (FRP) assay, which utilizes probe hybridization rather than poly(A) capture, has enabled transcriptomic profiling of formalin-fixed paraffin-embedded (FFPE) samples, raising the possibility of extending single-cell analyses to archived clinical specimens^9,10^. FFPE specimens are routinely generated as part of standard clinical care and stored in pathology archives, often with extensive clinical annotation, treatment history, and long-term outcome data. The ability to perform single-cell or single-nucleus transcriptomics on FFPE tissue would enable retrospective analyses of rare osteosarcoma subtypes that are otherwise inaccessible to fresh-tissue studies. Moreover, access to archived specimens from large institutional collections could substantially increase cohort sizes, facilitate studies of disease recurrence and metastasis, and enable correlation of cellular states with clinical outcomes.

However, the extent to which FRP faithfully preserves osteosarcoma cell states, lineage programs, and genomic alterations remains incompletely understood. In this study, we performed FRP on matched FFPE and Fixed-Frozen osteosarcoma specimens representing osteoblastic, chondroblastic, periosteal, and dedifferentiated low-grade subtypes. By comparing transcriptional profiles, cellular composition, and inferred copy-number alterations across preservation methods, we sought to determine whether archived FFPE specimens can reliably capture the biological features of osteosarcoma and serve as a practical platform for retrospective single-cell studies of rare sarcoma subtypes.

## Methods

### Human osteosarcoma specimens and sample processing

Archived FFPE tumor tissue sections were obtained from four patients diagnosed with osteosarcoma at The University of Texas MD Anderson Cancer Center. All cases were reviewed, and diagnoses were confirmed by board-certified pathologists using established histopathologic criteria. Matched osteosarcoma tumor specimens were obtained under IRB-approved protocols (LAB08-0151, LAB03-0320, and PA14-1067). For each case (n = 4), tumor tissue was divided and processed as either Fixed-Frozen or de-calcified FFPE material. Fixed-Frozen specimens were initially snap-frozen and stored at −80°C, then removed from OCT, cut into 40-60 mg tissue pieces, fixed in 4% paraformaldehyde (PFA) overnight, washed with PBS, and processed for nuclear isolation. FFPE blocks were prepared using standard fixation and embedding procedures and stored at room temperature.

### FFPE tissue sectioning and RNA quality assessment

FFPE tissue blocks were sectioned at 10 μm on a microtome, and the initial exposed sections were discarded to minimize oxidation artifacts. Sections were collected into RNase-free tubes under RNase-free conditions. RNA extraction for quality assessment was performed using the Qiagen RNeasy FFPE Kit according to the manufacturer’s instructions.

RNA quantity was measured using a fluorometric assay, and RNA quality was assessed using fragment-size distribution metrics. In particular, the DV200 metric (the percentage of RNA fragments >200 nucleotides) was used as an indicator of RNA integrity, as it reliably determines sequencing suitability for degraded FFPE samples.

### FFPE tissue processing and cell isolation using gentleMACS dissociation

Formalin-fixed paraffin-embedded (FFPE) osteosarcoma tissue blocks were processed for single-nucleus RNA sequencing using an enzymatic and mechanical dissociation workflow adapted from the Chromium Fixed RNA Profiling protocol (10x Genomics, CG000632 RevB).

FFPE blocks were sectioned at 25 μm, and two sections per sample were transferred into gentleMACS C Tubes. Sections were deparaffinized and rehydrated through sequential incubations in xylene (3 × 10 min), followed by graded ethanol washes (100%, 70%, and 50%) and a final wash in nuclease-free water. Samples were then equilibrated in phosphate-buffered saline (PBS) and kept on ice before dissociation.

### Fixed-Frozen processing using gentleMACS dissociation

For tissue (Fixed-Frozen) digestion, a Dissociation Enzyme Mix consisting of Liberase TH diluted in RPMI medium was prepared fresh and pre-warmed to 37°C. A total of 2 mL of enzyme mix was added to each sample to ensure complete submersion of tissue sections.

Samples were mechanically and enzymatically dissociated using the gentleMACS Octo Dissociator with heating, running the 37C_FFPE_1 program (∼48 min), which combines controlled agitation with enzymatic incubation to facilitate tissue breakdown.

After dissociation, samples were briefly centrifuged (∼300 × g, 1 min), and the resulting suspension was passed through a 30 μm cell strainer to remove debris and undigested material. The strainer and the original tube were rinsed with cold PBS to maximize cell recovery. The filtered suspension was then centrifuged at 850 × g for 5 min at 4°C, and the supernatant was carefully removed.

The nuclei pellet was resuspended in 0.5 mL of chilled Quenching Buffer supplemented with RNase inhibitors and kept on ice before downstream processing.

### Cell counting and preparation for single-nucleus RNA sequencing

Cell concentration was determined using an automated cell counter (Cellometer K2) following staining with propidium iodide to distinguish intact cells from debris. Fluorescence-based counting was used to ensure accurate quantification in the presence of FFPE-associated debris.

### Downstream library preparation

Isolated nuclei were processed for single-nucleus RNA sequencing on a droplet-based platform (10x Genomics Chromium) following the manufacturer’s guidelines for fixed or nuclear inputs. Libraries were sequenced on an Illumina platform to generate transcriptomic profiles for downstream analysis. Sequencing data were processed using standard single-cell RNA-seq preprocessing pipelines to generate gene-by-nucleus count matrices. Quality control metrics, including the number of recovered nuclei, unique molecular identifiers (UMIs), detected genes per nucleus, and the proportion of confidently mapped sequencing reads, were calculated for each sample and preservation condition.

### Data Integration and Batch Correction

To integrate paired Fixed-Frozen and FFPE datasets, five dimensionality reduction and integration strategies implemented in Seurat were evaluated: principal component analysis (PCA), canonical correlation analysis (CCA), Harmony, mutual nearest neighbors (MNN), and reciprocal PCA (RPCA)^11^. For each method, a shared nearest-neighbor (SNN) graph was generated using *k* = 30 nearest neighbors, followed by Louvain community detection with a clustering resolution of 1.0.

Integration performance was assessed by evaluating the extent to which cluster composition was preserved across preservation conditions. For each cluster, the distribution of cells originating from Fixed-Frozen and FFPE samples was compared using Pearson’s chi-squared test. Under the null hypothesis, the proportion of cells from each preservation condition within a cluster was expected to reflect the overall cell distribution across all datasets. Significant deviations from the expected distribution indicated incomplete cell mixing and the persistence of batch-associated effects.

To assess the quality and uniformity of batch integration within the clusters, we utilized two distinct mathematical diagnostics via the batchelor package^12^:

### Compositional Proportionality (clusterAbundanceTest)

Pearson’s chi-squared (χ*²*) tests were performed for each cluster. Deviations from expected proportions were evaluated using the resulting *p*-values to flag potential incomplete mixing or batch-specific population biases.

### Log-Abundance Variance (clusterAbundanceVar)

To quantify relative abundance shifts across batches without scale artifacts from rare populations, log-normalized abundances for each cluster were computed across batches using a default stabilizing pseudo-count of 10. The dimensionless variance of these log-abundances was calculated across batches for each independent cluster. Since the raw log-abundance variance treats all clusters equally, we calculated an integration score as a size-weighted average of the cluster-specific variances, weighted as the sum of each variance multiplied by the cluster size then divided by the total number of cells.

### Cell Type Annotation

Following integration, cell clusters were annotated using a two-step approach. Initial cluster identities were assigned using SingleR-based reference mapping^13^. Subsequently, all clusters were manually evaluated using established lineage-specific marker genes relevant to osteosarcoma biology.

### Gene Set Enrichment Analysis

To further validate cluster identities, gene set enrichment analysis was performed using gene sets derived from the Jensen TISSUES and CellMarker 2.0 databases, as implemented in the *SeuratExtend* package^14,15^. For each cluster, enrichment scores were calculated using AUCell to quantify the correspondence between cluster-specific gene expression profiles and curated tissue- and cell-type-associated gene sets. Analysis was restricted to gene sets relevant to bone biology, mesenchymal differentiation, and skeletal development.

### Copy Number Variation Analysis

To infer large-scale chromosomal copy number alterations from the single-nucleus RNA sequencing data, we performed copy number variation (CNV) analysis using the inferCNV (1.20.0) R package^16^. Raw gene expression count matrices were extracted from the integrated Seurat object. Cell annotations were obtained from metadata-derived cell type assignments generated from the integrated dataset.

Clusters representing putative malignant osteosarcoma populations were designated as tumor cells and included the following annotations: Osteoblastic, Chondroblastic, Dediff MDM2/CDK4, Periosteal, Fibroblastic, MSC-like, Smooth muscle-like, and Proliferating. All remaining non-malignant cell populations were used as reference cells for CNV inference. Reference groups, therefore, consisted of immune, endothelial, and other stromal populations lacking evidence of malignant transformation.

CNV inference was performed using the infercnv::run() function with parameters optimized for droplet-based 10x Genomics single-cell sequencing data. Hidden Markov Model (HMM)-based CNV prediction was enabled (HMM = TRUE) to classify chromosomal regions into distinct copy number states. The final inferCNV object, containing denoised CNV predictions and HMM-derived copy-number calls, was stored for downstream visualization and comparative analyses.

In addition, we evaluated CNVs individually for each sample using the CopyKAT^17^ package on raw count matrices extracted from Seurat subsets. Analyses were conducted using gene symbol identifiers (id.type = "S"), reference genome hg20 (GRCh38), a window size of 25 genes (win.size = 25), a minimum chromosome gene threshold of 5 (ngene.chr = 5), a Kolmogorov-Smirnov cutoff of 0.2 (KS.cut = 0.2), and Euclidean distance.

### Data Availability

Sequenced data will be available upon final publication.

## Results

To evaluate the feasibility and comparability of Fixed RNA Profiling (FRP) from archived material, we performed FRP on four matched osteosarcoma specimens processed as snap-frozen and subsequently fixed (Fixed-Frozen) or formalin-fixed paraffin-embedded (FFPE) samples (**Fig. 1A**). We aimed for at least 50 mg of tissue for the Fixed-Frozen and two 25-micron scrolls for FFPE. DV200 for the FFPE ranged from 40 to 53%. There were also distinct qualitative differences in dissociation, with the FFPE specimens showing larger debris (**Supplementary Fig. 1**). Cell concentration prior to loading was similar between the two specimen types in each pair (**Supplementary Table 1**). Across all samples, successful nuclei capture was achieved in both preservation conditions, although clear quantitative differences in transcript complexity were observed. Nuclei derived from frozen tissues consistently exhibited higher recovered cell counts, transcript counts and gene detection per nucleus compared to their FFPE counterparts (**Fig. 1B–D**). Fixed-Frozen (5201±1704 cells) had higher cell counts than FFPE (1185±412 cells), which may be attributed to tissue area in the FFPE scrolls. Confidently mapped reads were similar for Fixed-Frozen (64%±13%) and FFPE (55%±17%) (**Fig. 1C** and **Supplementary Table 2**). Higher UMIs and genes were detected in Fixed-Frozen (6953±4065 UMIs and 2107±713 genes) than in FFPE (1643±290 UMIs and 935±110 genes) (**Supplementary Table 2**). Similarly, the number of detected genes per nucleus was consistently reduced in FFPE samples, reflecting expected RNA fragmentation and degradation associated with formalin fixation and storage conditions (**Fig. 1D**). Regarding the higher number of cells acquired from the Fixed-Frozen specimens, we cannot rule out differences in overall tissue mass acquired between FFPE and Fixed-Frozen samples as a cause of the reduction in cell count (**Fig. 1B**, **Supplementary Table 1**).

**Figure 1.**
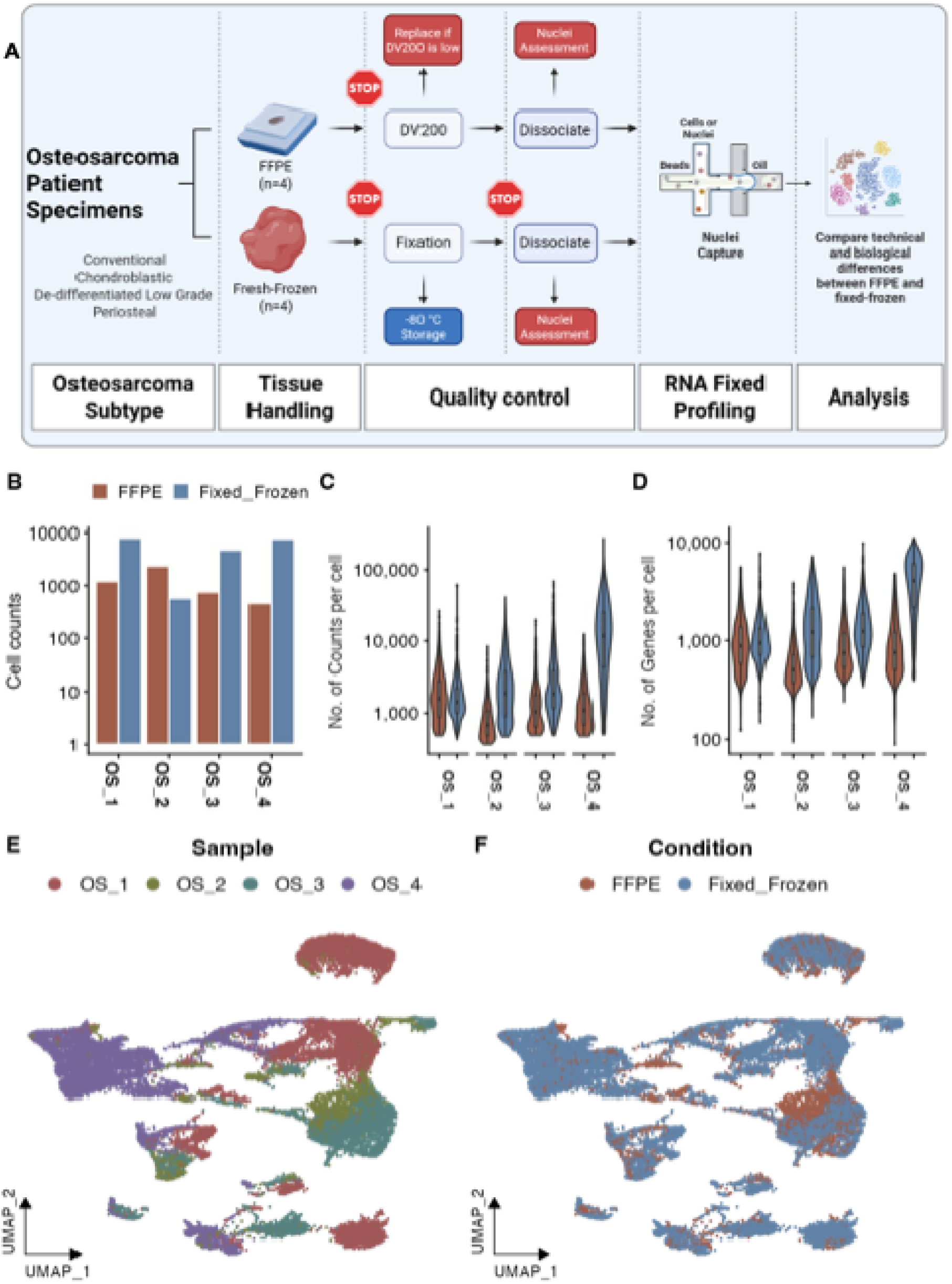
Quality assessment and integrative analysis of matched frozen and FFPE osteosarcoma snRNA-seq datasets. (A) Schema of workflow from FFPE samples to analysis of snRNA-seq. (B) Bar plots summarizing the total number of nuclei recovered per sample and condition. (C) Violin plots showing the distribution of total UMI counts per nucleus across four osteosarcoma samples (OS_1–OS_4), comparing FFPE (brown) and frozen (blue) conditions. Frozen samples exhibit higher transcript counts and broader distributions relative to FFPE samples. (D) Violin plots displaying the number of detected genes per nucleus for each sample and condition. Frozen nuclei consistently show increased gene detection compared to FFPE-derived nuclei, consistent with reduced RNA integrity in FFPE material. (E) Two-dimensional UMAP embedding of all nuclei following joint integrations showing nuclei colored by sample identity (OS_1–OS_4), illustrating inter-sample heterogeneity. (F) UMAP where nuclei colored by preservation condition (FFPE vs frozen).

To assess integration performance between the Fixed-Frozen and FFPE datasets, we compared five dimensionality reduction and integration methods implemented in Seurat: principal component analysis (PCA, **Supplementary Fig. 2A**), canonical correlation analysis (CCA, **Supplementary Fig. 2B**), Harmony (**Supplementary Fig. 2C**), mutual nearest neighbors (MNN, **Supplementary Fig. 2D**), and reciprocal PCA (RPCA, **Supplementary Fig. 2E**). To evaluate the extent to which cluster composition was preserved between paired Fixed-Frozen and FFPE samples, we compared the distribution of cells across conditions within each cluster using Pearson’s chi-squared test. Under the null hypothesis, the proportion of cells from each condition was expected to reflect the overall cell distribution across batches. Significant deviations from these expected proportions (i.e., smaller *p*-values) indicate unequal representation of cells from the two conditions within a cluster, suggesting incomplete integration and residual batch effects. The proportion of clusters exhibiting significant differences in cell composition between conditions (*p* < 1 × 10⁻¹□) varied across integration methods, indicating differences in integration performance. CCA yielded the fewest significantly biased clusters (41%), suggesting the most effective removal of batch effects, followed by RPCA (60%), Harmony (68%), MNN (71%), and PCA (82%) (**Supplementary Fig. 2F**). Next, we used a size-weighted average of the cluster abundance variance to reduce bias introduced by the variance of smaller clusters. CCA yielded the lowest size-weighted average of variance (1.37), followed by Harmony (1.38), RPCA (2.46), MNN (2.80), and PCA (9.46). Overall, these results suggest that CCA (**Fig. 1E–F**) achieved the greatest mixing of Fixed-Frozen and FFPE cells and provided the strongest correction for batch-associated variation.

To annotate the cells after integration, we performed cluster-level SingleR annotation followed by cluster-by-cluster evaluation using classical markers and pathology-designated diagnosis (**Fig. 2A**, **Supplementary Figure 3A**, and **Supplementary Table 3**). We included lineage-specific markers, including osteoblastic, chondroblastic, and fibroblastic genes (**Fig. 2B**). In addition, *MDM2* and *CDK4* gene expression was evaluated due to the inclusion of a dedifferentiated low-grade osteosarcoma patient (OS-3). The osteoblastic cluster exhibited high expression of osteogenic differentiation markers, including *RUNX2*, *CDH11*, and *IBSP*, as well as mesenchymal stem cell-associated genes such as *NT5E* (CD73) and *ALPL*^7^. The chondroblastic cluster expressed the chondrogenic transcription factor *SOX9* and the extracellular matrix component *ACAN*. In contrast, the fibroblastic cluster showed strong *COL1A1* expression but lower expression of lineage-defining markers of osteoblastic or chondroblastic lineages. Malignant cells from the OS-3 (dedifferentiated low-grade osteosarcoma) formed a distinct cluster termed Dediff MDM2/CDK4 and expressed osteoblastic and chondroblastic genes, with high expression of *MDM2* and *CDK4*^18^. The Periosteal cluster, derived from OS-2, similarly expressed osteoblastic genes but did not express *MDM2* or *CDK4*. Smooth muscle-like cells expressed fibroblast genes as well as contractile markers *ACTA2* and *TAGLN*, indicative of smooth muscle differentiation. The MSC-like cluster, interestingly, had mixed expression of osteoblastic, fibroblastic, and MSC genes, suggesting an intermediate or less-differentiated mesenchymal state. AUCell scores for each cluster were benchmarked against the CellMarker 2.0 database (**Supplementary Figure 3B**). We limited the gene sets to tissue types that contained osteoblasts or chondroblasts. In addition, we identified non-mesenchymal cells including osteoclasts (*CTSK)*, endothelial cells, macrophages (Lipid-associated macrophage: *APOC1*, Inflammatory-associated macrophage: *TREM1*, and CD163+ macrophage: *CD163*), and lymphocytes (**Supplementary Figure 3C,D**). Differentially expressed gene analysis also supported the annotations (**Supplementary Figure 3E** and **Supplementary Table 3**).

**Figure 2.**
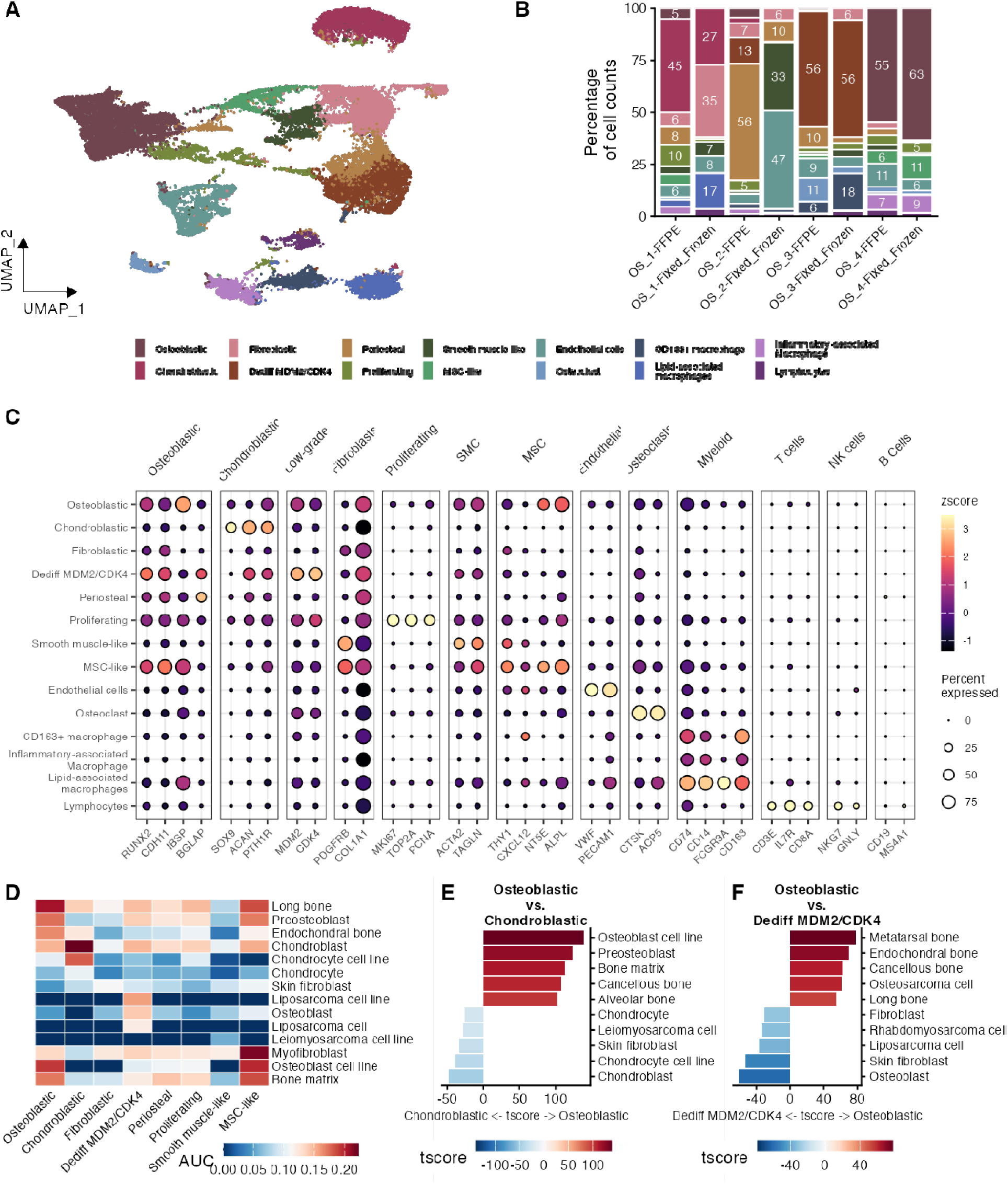
Annotation of cell types in matched frozen and FFPE osteosarcoma archival specimens. (A) UMAP of the integrated dataset with annotated cell types. (B) Dot plot of expression and abundance for genes related to mesenchymal lineages, stromal cells, and immune cells. (C) Bar plots showing the distribution of cell types across each specimen sequenced in the dataset. (D) AUC scores for each cell type in the Jensen TISSUES gene set, limited to bone and mesenchymal tissues. (E) The comparison between the Osteoblastic and Chondroblastic clusters reiterates the designated cell types, as indicated by high AUC scores in their respective lineages. (F) The comparison between the Osteoblastic and Dediff MDM2/CDK4 clusters further reiterates the designated cell types.

Cell-type proportion differed between some matched samples, however we did not control for adjacent tissue collection, therefore differences cannot be attributed to preservation method alone. In general, cell type proportions reflected the diagnoses. OS-1 was diagnosed as chondroblastic osteosarcoma, and OS-1 FFPE was accordingly dominated by the chondroblastic cluster, while the paired Fixed-Frozen sample had almost equal proportions of chondroblastic and fibroblastic clusters (**Fig. 2C**). The OS-2 pair varied more distinctly across clusters, with the FFPE sample dominated by a periosteal population and the Fixed-Frozen by a smooth muscle-like population. Both OS-3 samples mainly comprised a cluster with high MDM2 and CDK4 expression. Both samples of OS-4 were mainly composed of an osteoblastic cluster with a smaller portion of MSC-like cells (**Fig. 2C**). Using the Jensen TISSUES gene sets, we performed a gene set analysis that calculates the AUCell for each cluster and each gene set (**Fig. 2D**)^19^. We limited the gene sets to lineages related to bone and mesenchymal stem cell biology. Each annotated cluster showed strong enrichment for the expected gene sets. For instance, the osteoblastic cluster was enriched with the Osteoblast cell line, Bone matrix, and Long bone gene sets, while the chondroblastic cluster was enriched with the Chondroblast and Chondrocyte cell line gene sets (**Fig. 2E**). The MSC-like cluster showed enrichment for osteoblast, chondroblast, and myofibroblast gene sets, as evidenced by the dot plot (**Fig. 2B,D**). Notably, the Dediff MDM2/CDK4 cluster was enriched for both the Liposarcoma cell line and Osteoblast gene sets (**Fig. 2F**).

Next, we evaluated concordance between the transcriptomic profiling of the paired Fixed-Frozen and FFPE specimens. All four pairs showed high correlation between features per cell and UMI counts per cell, regardless of tissue preservation method (**Supplementary Fig. 4A**). The pseudobulk log-transformed expression for each gene was also relatively high for each pair of osteosarcoma specimens (**Supplementary Fig. 4B**). OS-2 had lower correlation owing to the larger difference in cellular composition between the Fixed-Frozen and FFPE specimens. When we evaluated for expected osteosarcoma markers, we again found high concordance. For instance, OS-1 was diagnosed as a chondroblastic osteosarcoma and had high expression of chondroblastic markers (**Supplementary Fig. 4C**). The chondroblastic cluster also had similar transcriptomic profiles between Fixed-Frozen and FFPE (**Supplementary Fig. 4D**, R^2^ = 0.84, *p* < 2.2e-16). Similarly, OS-4, diagnosed as conventional osteosarcoma, had high expression of osteoblastic markers (**Supplementary Fig. 4C**). The osteoblastic cluster had similar transcriptomic profiles for OS-4 Fixed-Frozen and FFPE (**Supplementary Fig. 4D**, R^2^ = 0.9, *p* < 2.2e-16). Overall, the results show that FFPE samples largely recapitulate the transcriptional features and cell-state composition observed in matched Fixed-Frozen samples. However, the degree of concordance varies among samples and cell states. To better delineate these differences, we calculated the Jensen-Shannon Divergence (JSD), which quantifies the similarity or distance between two probability distributions or in our case the cell type proportion, between FFPE and Fixed-Frozen pairs. Next, we perform the chi-squared test of independence, assuming that both datasets share identical underlying cell-type proportions. Pearson residuals were then used to identify the cell populations contributing most strongly to any observed differences. The JSD results showed that OS-4 had the lowest divergence suggesting that the cell type proportions were similar or concordant (**Supplementary Fig. 4E**). In contrast, OS-2 had the largest divergence, suggesting that the cell type proportions were not similar between FFPE and Fixed-Frozen. This may also explain the lower transcriptomic correlation in OS-2 between Fixed-Frozen and FFPE. Consistent with the JSD analysis, the chi-squared analysis showed that OS-4 did not differ between FFPE and Fixed-Frozen, unlike the other osteosarcoma pairs. Contrastingly, for OS-2, Periosteal or Osteoblastic cells were strongly enriched in the FFPE sample, whereas Endothelial and Smooth muscle-like cells were enriched in the Fixed-Frozen sample.

Despite the high transcriptomic concordance, we next evaluated whether FFPE-preserved specimens showed any transcriptomic biases imparted from the preservation differences. To do so, we performed a Wilcoxon Rank Sum test between the FFPE and Fixed-Frozen specimens. Remarkably, we observed a set of genes that were consistently depleted in the FFPE but remained expressed in the Fixed-Frozen specimens (**Fig. 3A and Supplementary Table 4**). Pathway analysis using GO terms identified a large proportion of missing genes from FFPE as related to RNA splicing (**Fig. 3B**). On the other hand, we also observed that genes enriched in FFPE were related to oxidative phosphorylation and mitochondria. These results suggest that differences in specimen preservation impart transcriptomic biases. We reason that FFPE processing induces cross-linking and fragmentation of RNA, which may disproportionately affect longer transcripts, such as those with many exons. These transcripts generate multiple isoforms and genes with high GC content, leading to secondary structures that may be most affected^20–23^. To better evaluate this, we used our set of enriched genes (log2FC > 2) and calculated the transcript length and GC content for each gene. We found associated enrichments of longer transcript length and higher GC content in the Fixed-Frozen specimens, suggesting that these transcripts may be lost in the FFPE specimens (**Fig. 3C-D**). We observed this effect regardless of cell-type annotation in our dataset when comparing the expression values of transcripts longer than 10,000 bp between the FFPE and Fixed-Frozen samples (**Supplementary Fig. 5A**). There was a clear trend of transcript expression decrease in FFPE as the length of the transcript increased (**Supplementary Fig. 5B**). The log fold-change of Fixed-Frozen versus FFPE was positively correlated with transcript length (**Supplementary Fig. 5C**).

**Figure 3.**
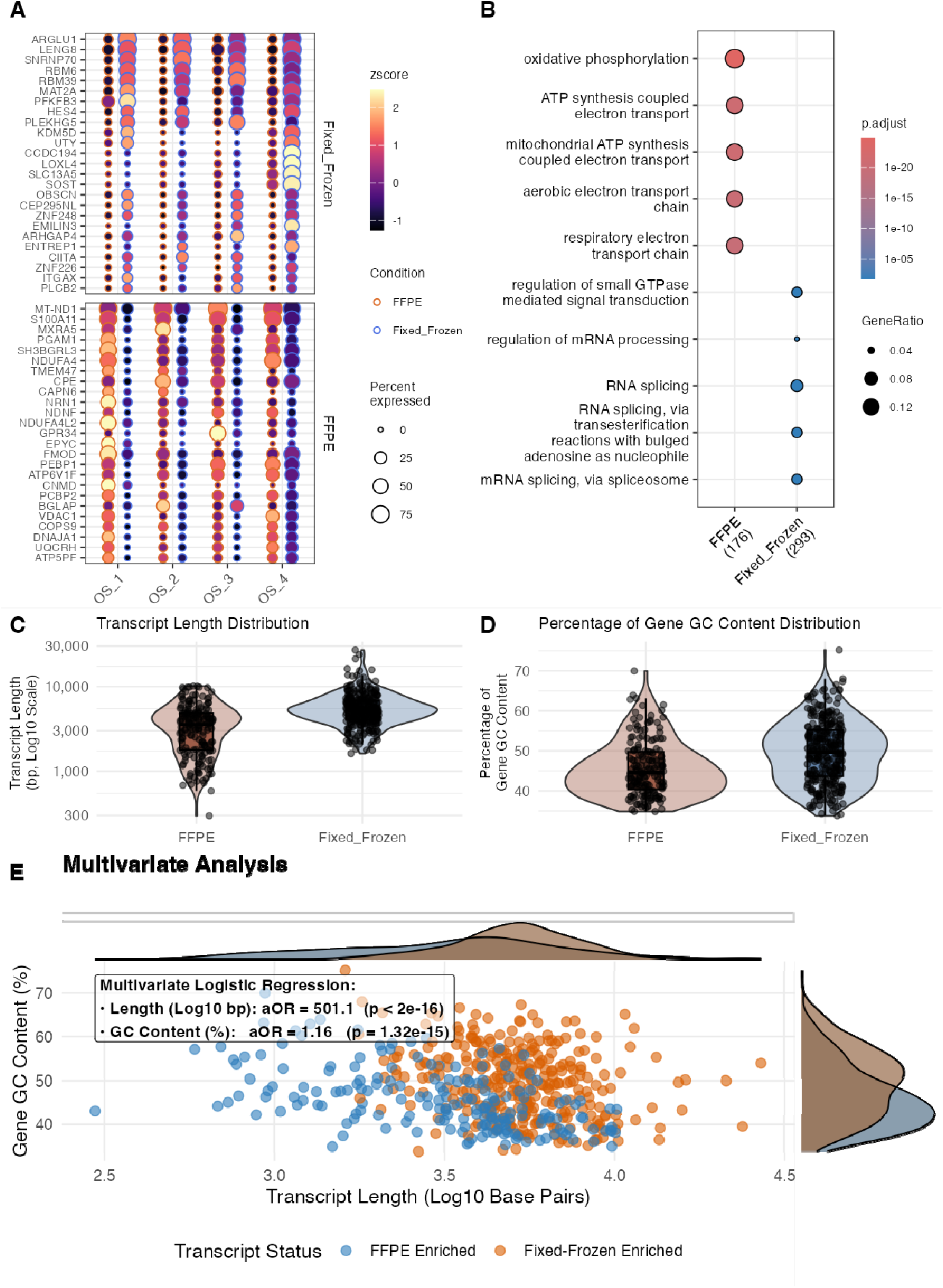
Transcriptomic biases were detected in the FFPE compared to the Fix-Frozen samples. (A) Top genes conserved in Fixed-Frozen samples but missing from FFPE samples. (B) Gene Ontology (GO) enrichment analysis of differentially expressed genes comparing FFPE and Fixed-Frozen specimens. Genes enriched in Fixed-Frozen samples were predominantly associated with RNA splicing, mRNA processing, and small GTPase regulation, whereas transcripts enriched in FFPE samples were associated with oxidative phosphorylation, mitochondrial ATP synthesis, and electron transport chain pathways. Dot size represents the gene ratio, and color indicates the adjusted p-value. (C) Violin plot comparing transcript length distributions and (D) GC content distributions between transcripts retained in Fixed-Frozen samples and those depleted in FFPE samples. Transcripts preferentially detected in Fixed-Frozen specimens exhibited significantly greater transcript lengths and GC content, suggesting that longer transcripts and genes with higher GC content are more susceptible to loss during FFPE processing. (E) Scatter plot depicting the relationship between transcript length and GC content for genes classified as retained (blue) or lost (orange) in FFPE specimens. Multivariable logistic regression demonstrated that both transcript length (log10 base pairs; OR = 501.1, *p* < 2 × 10⁻¹□) and GC content (OR = 1.16, *p* = 1.3 × 10⁻¹□) were significantly associated with transcript retention, indicating that FFPE processing disproportionately affects long, GC-rich transcripts.

To determine whether transcript length and GC content independently influenced transcript dropout, we performed a multivariable logistic regression analysis (**Fig. 3E**). We found that both transcript length and GC content were significantly associated with transcript retention in Fixed-Frozen, with longer transcripts showing the strongest effect (adjusted OR = 501.1, p < 2e-16while higher GC content was also independently associated with preservation bias (adjusted OR = 1.16, p = 1.3e-15). Collectively, these findings indicate that FFPE processing reduces the recovery of long, GC-rich transcripts, likely due to fixation-induced RNA fragmentation and cross-linking.

Given that Fixed-Frozen specimens were more enriched with longer transcripts than those recovered from FFPE, we compared the gene-length-bias score developed from our prior publication between FFPE and Fixed-Frozen^3^. This revealed a negative enrichment for the length-bias gene set in the FFPE specimens, consistent with the prior analysis (**Supplementary Fig. 6A**). Across all four osteosarcoma cases, Fixed-Frozen samples displayed significantly higher length bias scores than FFPE samples (**Supplementary Fig. 6B**, all comparisons *p* < 0.0001), indicating preferential recovery of longer transcripts in frozen tissue. We found the largest effect observed in OS-1 (effect size = −1.73, 95% CI −1.79 to −1.67), followed by OS-3 (−0.98, 95% CI −1.05 to −0.90), OS-2 (−0.77, 95% CI −0.86 to −0.67), and OS-4 (−0.45, 95% CI −0.54 to −0.35) (**Supplementary Fig. 6C**). These findings indicate a consistent depletion of longer transcripts in FFPE-derived FRP data, supporting the hypothesis that formalin fixation and RNA fragmentation preferentially reduce recovery of long transcripts.

Since high mitochondrial gene content was detected in the FFPE specimen, we evaluated a dissociation stress score using AUCell^3^. As with the transcript-length bias, we also observed negative enrichment in the dissociation stress score, suggesting that the Fixed-Frozen samples may upregulate stress-response genes during freeze-thaw (**Supplementary Fig. 6D**). Comparison of dissociation stress between FFPE and matched Fixed-Frozen specimens showed variable effect across samples (**Supplementary Fig. 6E**). OS-1 showed a minor increase in dissociation stress in FFPE relative to Fixed-Frozen tissue (effect size = 0.277, 95% CI 0.216 to 0.338), whereas OS-2, OS-3, and OS-4 exhibited progressively lower dissociation stress in FFPE specimens (effect sizes = −0.568, −0.109, and −0.926, respectively), with the largest difference observed in OS-4 (95% CI −1.021 to −0.832) (**Supplementary Fig. 6F**).

Given the genomic complexity of OS, we used tools such as inferCNV and CopyKAT to estimate copy-number variation across osteosarcoma specimens^16,17^. We observed heterogeneity among the malignant clusters in copy-number gains and losses. To better evaluate whether the Fixed-Frozen and FFPE samples recapitulated common CNVs in osteosarcoma, we investigated the inferred gains and losses from inferCNV (**Fig. 4A**). We compared the inferCNV predicted gains and losses between Fixed-Frozen and FFPE pairs, and the paired-comparison using a t-test showed no difference between most pairs. OS-2 showed a statistically significant difference between Fixed-Frozen and FFPE for both predicted gains and losses (**Supplementary Fig. 7A**). This may be attributable to the different proportions of cell populations we detected earlier. To assess preservation of genomic alterations across sample preparation methods, we compared inferred CNV gain/loss profiles between matched Fixed-Frozen and FFPE osteosarcoma specimens using Pearson correlation (**Supplementary Fig. 7B**). Matched pairs generally exhibited higher correlations than unrelated tumors, indicating that major chromosomal alterations were preserved across preservation methods. The strongest CNV concordance was observed for OS-3 (r = 0.82), followed by OS-4 (r = 0.51) and OS-1 (r = 0.50), whereas OS-2 showed lower concordance across preservation methods (r = 0.34). Correlations between unrelated tumors were generally weak (r = −0.11 to 0.37), reflecting substantial inter-patient genomic heterogeneity. We observed that the malignant cell clusters, including Osteoblastic and Chondroblastic, had the highest number of predicted CNVs, including both gains and losses. Reference cells also had predicted gains and losses, which are most likely false positives. To reduce false positives, we filtered for CNVs predicted in malignant cells with multiple gains or complete losses, which detected the most gains in chromosomes 1, 2, 12, 17, and 19, while the most losses in chromosomes 3, 5, 6, 17, and 19 (**Supplementary Fig. 7C-D**). The malignant cells from OS-3 exhibited amplification of chromosome 12, leading to overexpression of the oncogenes *MDM2* and *CDK4*. Further evaluation of the predicted CNV profiles revealed recurrent loss of *RB1* and *TP53* across multiple malignant populations, particularly within the osteoblastic and chondroblastic clusters, highlighting genomic alterations commonly associated with osteosarcoma pathogenesis (**Fig. 4B** and **Supplementary Fig. 7E**)^1,24^.

**Figure 4.**
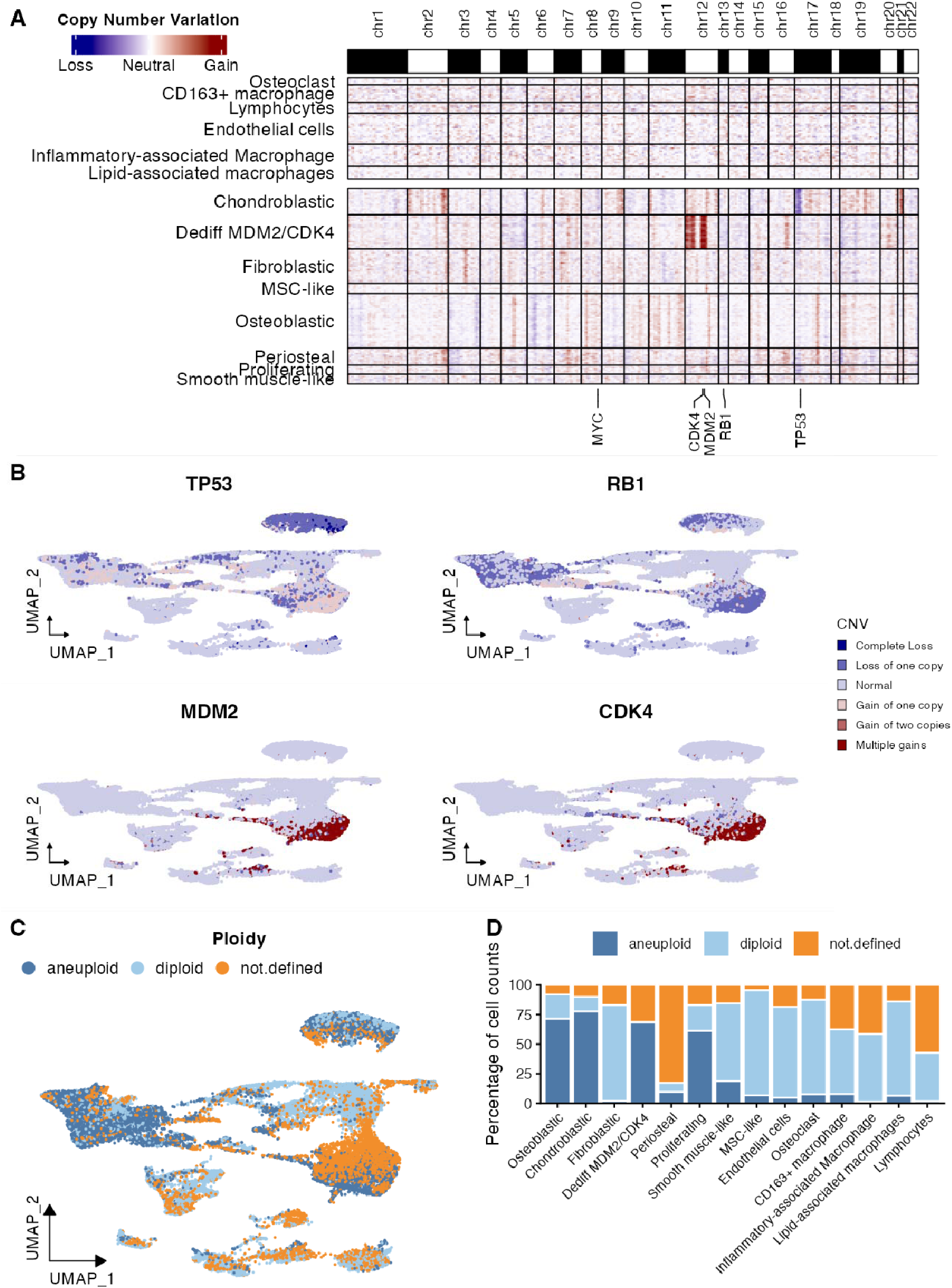
Predicted copy number variations align with pathological diagnosis. (A) InferCNV was applied to the combined Fixed-Frozen and FFPE FRP datasets. MYC, CDK4, MDM2, RB1, and TP53 are denoted in the heatmap with expected gains or losses. (B) UMAP depicts predicted copy-number gain or loss for each of these genes. MDM2 and CDK4 showed predicted copy-number gains, and TP53 and RB1 showed predicted copy-number losses. (C) CopyKAT analysis classified individual cells according to ploidy status. (D) The proportion of aneuploid, diploid, and unclassified cells across annotated cell populations. Malignant cell populations showed a higher fraction of aneuploid cells than non-malignant populations.

The CopyKAT predictions for malignant cells were concordant with the results of the inferCNV analysis (**Supplementary Fig. 8**). For instance, the Dediff MDM2/CDK4 cluster, which was associated with amplifications on chr12q, showed the highest correlation (r = 0.78). Other malignant clusters included Osteoblastic (r = 0.56) and Chondroblastic (r = 0.60), which also agreed between inferCNV and CopyKAT. Many stromal and immune cells showed low or near-zero concordance. Importantly, malignant clusters were predominantly classified as aneuploid by CopyKAT (**Fig. 4C-D**). In contrast, fibroblastic and MSC-like cells were predominantly diploid, as predicted by the low CNV values in both inferCNV and CopyKAT (**Fig. 4D**).

Next, we sought to evaluate mesenchymal differentiation states in the dataset and to discern differences between FFPE and Fixed-Frozen specimens. We utilized our prior developed mesenchymal tissue landscape (MTL), which consisted of 12 distinct archetypes derived from non-negative matrix factorization of MSCs undergoing adipogenic, osteogenic, or chondrogenic differentiation^2^. For each archetype, we selected the top 100 marker genes and calculated the AUCell score for each cell (**Supplementary Fig. 9A**). The osteoblastic cluster was predominantly characterized by archetypes 3 (A3) and 4 (A4), corresponding to a differentiated but lineage-uncommitted state. Notably, these cells also showed enrichment in A1 and A7, which are associated with stemness and osteoblastic differentiation, respectively, highlighting an aberrant differentiation program and cellular heterogeneity within this population. The chondroblastic cluster was enriched with A10 and A11, which were associated with chondrogenesis. Interestingly, the MSC-like cluster, which did not exhibit the predicted CNV, showed similar enrichment for A7, suggesting these may be normal osteoblasts. Expression of the archetypes was also correlated, suggesting that archetypes act in characteristic combinations. For instance, A1 and A7, which are enriched in the osteoblastic cluster, are positively correlated (r =0.83, **Supplementary Fig. 9B**). On the other hand, A10 and A11 are correlated and enriched in the chondroblastic cluster (r = 0.82). Next, we evaluated gene-correlates by correlating gene expression of each cell to the AUCell score of each archetype. As expected, the archetypes are highly correlated to genes associated with mesenchymal programs and osteogenic and chondrogenic identity (**Supplementary Fig. 9C**). For instance, A10 and A11 are characterized by cartilage-specific collagens (*COL9A2/COL9A3/COL11A1/COL11A2*).

To further delineate these differentiation states within our dataset, we performed dimensionality reduction and clustering on the AUCell matrix (**Fig. 5A**). We reasoned that these AUCell clusters represent distinct combinations of archetype activities and therefore capture finer differentiation programs not fully resolved by conventional cell-type annotation alone. Consistent with this model, each transcriptional cell type comprised characteristic mixtures of AUCell clusters, revealing substantial intracluster heterogeneity (**Fig. 5B**).

**Figure 5.**
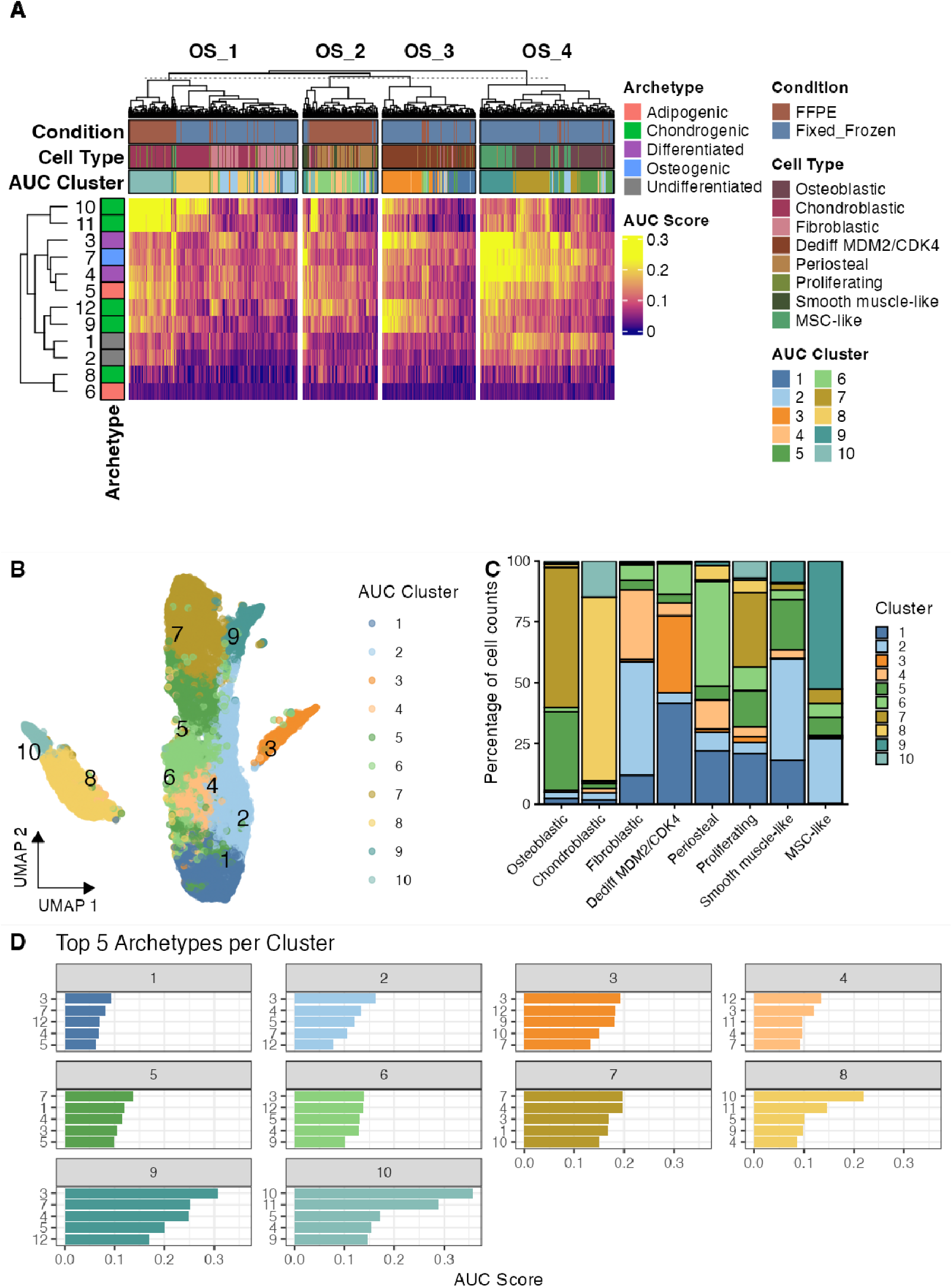
Identifying differentiation states in osteosarcoma data sets. (A) AUC scores for archetypes derived from MTL for each cell in the OS FRP data. Cells are annotated by condition (i.e., Fixed-Frozen or FFPE), cell type, and AUC cluster. A 97.5^th^-percentile AUC cutoff was used for visualization. (B) UMAP projection derived from AUC archetype scores separates cells by differentiation and lineage. (C) Cell populations are enriched for distinct AUC clusters, indicating unique transcriptional states within osteoblastic, chondroblastic, fibroblastic, and malignant osteosarcoma cell populations. (D) Top five archetypes associated with each AUC cluster, identifying the dominant differentiation programs that characterize each transcriptional state.

The Osteoblastic cluster was predominantly composed of AUCell clusters 5 and 7 (**Fig. 5C**). These clusters exhibit distinct archetype activities. Although both clusters were enriched with osteogenic A7 activity, they differed in the relative contribution of additional archetypes. For instance, AUCell cluster 7 was enriched for A4 and A3, with higher activity, compared to AUCell cluster 5, which showed lower activity of these two archetypes (**Fig. 5D**). Next, the Chondroblastic cluster was comprised of AUCell clusters 8 and 10, which correspondingly had high A10 and A11 activity, which are associated with chondroblast differentiation (**Fig. 5D**).

The fibroblastic and periosteal populations occupied intermediate states, also characterized by mixtures of multiple AUCell clusters. Fibroblastic cells were enriched for AUCell clusters 2 and 4, which were associated with A3, A4, A5, and A12, suggesting activation of mesenchymal remodeling programs rather than commitment to a specific osteogenic or chondrogenic lineage. Similarly, periosteal cells were distributed across AUCell clusters 1, 2, and 6, supporting the notion that periosteal osteosarcoma represents a distinct mesenchymal differentiation trajectory, with higher activity in osteogenic A7 than in the fibroblastic cluster.

The Dediff MDM2/CDK4 cluster appeared transcriptionally unique and is primarily composed of AUCell clusters 1, 3, and 6, which were associated with high activity of A3 and A12. Unlike the osteoblastic and chondroblastic populations, Dediff MDM2/CDK4 cells lacked dominant enrichment of terminal differentiation programs (i.e., A7 and A10), consistent with the poorly differentiated biology of this subtype.

Notably, the MSC-like cluster was largely composed of the AUCell clusters 2 and 9 and showed enrichment for A3, A4, and A7, despite lacking detectable CNV. Given the predominant osteogenic A7 activity and the absence of aneuploidy, this suggests that these cells may represent normal osteoprogenitor or osteoblast cells rather than malignant tumor cells. In contrast, smooth muscle-like cells were distributed across AUCell clusters 1, 2, and 5, reflecting a transcriptionally diverse population with mesenchymal features from A3, A4, and A7, with much lower activity than Osteoblastic and MSC-like.

Although the major archetype programs were preserved between matched FFPE and Fixed-Frozen specimens, the distribution of cells among AUCell-defined clusters varied substantially across sample pairs (**Supplementary Fig. 9E**). For example, OS-1 FFPE was dominated by AUCell Cluster 10. In contrast, the matched Fixed-Frozen specimen contained a larger proportion of cluster 8, despite both samples exhibiting strong enrichment for the chondrogenic A10 and A11. Similar shifts in cluster abundance were observed in OS-2 and OS-4, whereas OS-3 showed the highest concordance across preservation methods. For instance, in OS-4, FFPE contains more Cluster 5, whereas Fixed-Frozen contains more Cluster 7. We quantified these shifts in cluster proportions using JSD and chi-square analyses, finding a significant difference between FFPE and Fixed-Frozen (**Supplementary Fig. 9F**). These analyses corroborated our initial observations and suggested that the relative abundance of finer archetype-defined cellular states may be influenced by tissue sampling, intratumoral heterogeneity, or preservation-associated biases.

## Discussion

In this study, we sought to determine whether FFPE specimens could yield high-quality single-cell transcriptomic data comparable to matched fixed-frozen specimens, and further to identify potential transcriptomic biases introduced by the preservation method. To better compare FFPE and fresh-frozen specimens, we fixed the fresh-frozen samples before using the standard FRP protocol from 10x Genomics. Critically, preservation-method-associated differences appeared smaller than inter-patient differences, suggesting potential utility of this approach for analysis of FFPE archives.

Our analysis revealed similarities and differences between the FFPE and Fixed-Frozen data sets. We observed concordant osteosarcoma biology between the matched pairs, as determined by similar lineage markers. For instance, the OS-1 matched pairs were both enriched for chondroblastic markers, aligning with the diagnosis of chondroblastic osteosarcoma. Moreover, we observed concordant predicted CNVs between the matched pairs. OS-3, diagnosed as dedifferentiated low-grade, had the highest concordance, most likely reflecting the strong amplification in chromosome 12q. Beyond transcriptomics and genomics, we determined cell-type and cell-state concordance between the matched pairs. We identified similar cell-type proportions between matched pairs, although slight differences arose from the collection workflow or differing region sampling.

Perhaps the most striking finding is the potential technical enrichment of longer transcripts in Fixed-Frozen samples compared to FFPE. Despite the fact that the FRP assay uses targeted probe hybridization that requires only a 50 bp target region, rather than poly(A)-based capture, and should therefore be less susceptible to transcript length bias, we nevertheless observed a relative dropout of longer, GC-rich transcripts in the FFPE specimens^25,26^. This trend was consistently observed across all four osteosarcoma matched pairs, suggesting that it is unlikely to be a sample-specific effect. Factors like storage, age, or handling of the tissue could have contributed to this effect. For instance, FFPE processing includes several steps that can damage RNA, such as decalcification, formalin fixation, and thermal stress during paraffin embedding, which can contribute to RNA fragmentation and crosslinking, reducing probe accessibility^27^. In contrast, fixed-frozen tissue is rapidly flash-frozen, and in our study subjected to a milder fixation with PFA. In addition, the Fixed-Frozen specimens were enriched in mitochondrial genes and other genes associated with dissociation stress. Although the tissue was rapidly frozen, this enrichment may be related to freeze-thaw and physical changes in the cell.

Importantly, FRP enabled us to profile rare osteosarcoma subtypes such as periosteal and dedifferentiated low-grade, which are difficult to obtain as fresh specimens. Prior single-cell atlases are comprised mainly of high-grade osteosarcoma, and low-grade osteosarcoma has been largely absent^28^. OS-3, a low-grade central (intramedullary) osteosarcoma, featured amplification of chromosome 12q13-15, often involving amplification of *MDM2* and *CDK4*. Both genes were predicted to have copy-number amplification by inferCNV in OS-3 in concordance with the diagnosis. Because rare osteosarcoma subtypes account for only a small fraction of clinical cases, acquiring enough fresh tissue specimens for prospective studies remains challenging. The ability to profile archived FFPE material may therefore substantially broaden representation of uncommon histologies in future single-cell atlases and provide opportunities to correlate cellular states with long-term clinical outcomes.

This study has several limitations that must be acknowledged. First, the cohort size was small and did not capture the full spectrum of osteosarcoma heterogeneity. Second, the CNVs were inferred using two different software tools and were not validated by orthogonal genomic analyses. Third, a significant limitation of this study is that the differences observed between matched FFPE and Fixed-Frozen specimens may partly result from spatial heterogeneity and regional sampling effects rather than preservation-related artifacts. Since the paired specimens were not taken from the exact same microscopic regions, differences in cellular composition likely contributed to some of the variations, especially in OS-2. Still, this analysis detected a reproducible transcript-length dropout in the FFPE in four osteosarcoma pairs. The final point to consider is comparison to spatial techniques that can assess single-cell biology on FFPE specimens. Technologies such as spatial transcriptomics and imaging-based assays preserve tissue architecture and provide spatial context to the characterization of cellular states, but they often capture a more restricted set of transcripts or genes than whole-transcriptome RNA sequencing. In addition, accurate cell segmentation remains a major technical challenge in highly heterogeneous tumors such as osteosarcoma. While spatial methods offer important complementary insights, single-cell RNA sequencing with the Flex workflow can provide broader transcriptome coverage and may be less sensitive to segmentation-related artifacts.

In summary, our study demonstrates that FFPE specimens retain key biological and genomic changes comparable to those in Fixed-Frozen specimens. A significant advantage of FFPE specimens, particularly for rare cancers such as osteosarcoma, is that FFPE archives are typically linked to clinical annotations. These retrospective cohorts often contain long-term outcome data and diverse types of information, enabling investigations into associations with differentiation, treatment response, metastatic development, and survival. Our results also reinforce previous findings that specimen processing can introduce artifacts into transcriptomic data^3,29^. While fresh and frozen tissues often show dissociation-related stress signatures, FFPE samples tend to lose longer transcripts more frequently. Researchers should consider these preservation-related biases when designing experiments and comparing findings across studies.

## Author Contributions

DDT, AJL, VOL, and JAL conceived and designed the study. CA performed the experiments. DDT and KAM analyzed the data. AJL and DRI reviewed specimen histology. DDT and JAL drafted the manuscript. All authors critically revised the manuscript and approved the final version.

## Declaration of generative AI and AI-assisted technologies in the manuscript preparation process

During the preparation of this work, the author(s) used Grammarly and Microsoft Copilot for language editing, grammar correction, and improvements to readability. The authors reviewed and approved all revisions and take full responsibility for the manuscript’s content.

