## Supplementary Table 2 for "Single-Nucleus Transcriptomics of Archival Osteosarcoma Reveals Conserved Cell States and Genomic Alterations"

| sample | condition | Cell # | Mean Counts | SEM Counts | Mean Genes | SEM Genes | Mean Pct. Mito. | SEM Pct. Mito. |
|:---|:---:|---:|---:|---:|---:|---:|---:|---:|
| OS_1 | FFPE | 1,201.0 | 2,337.1 | 70.4 | 1,095.1 | 22.3 | 3.2 | 0.1 |
| OS_1 | Fixed_Frozen | 7,911.0 | 1,851.3 | 18.3 | 1,092.3 | 6.2 | 1.5 | 0.0 |
| OS_2 | FFPE | 2,331.0 | 917.4 | 14.6 | 607.4 | 7.5 | 5.1 | 0.1 |
| OS_2 | Fixed_Frozen | 569.0 | 3,426.7 | 193.7 | 1,617.8 | 52.2 | 2.8 | 0.3 |
| OS_3 | FFPE | 748.0 | 1,630.8 | 69.0 | 1,013.0 | 27.6 | 6.9 | 0.2 |
| OS_3 | Fixed_Frozen | 4,710.0 | 3,436.3 | 64.3 | 1,498.5 | 13.5 | 0.3 | 0.0 |
| OS_4 | FFPE | 459.0 | 1,688.4 | 81.8 | 1,025.1 | 37.6 | 5.2 | 0.2 |
| OS_4 | Fixed_Frozen | 7,616.0 | 19,099.0 | 257.7 | 4,217.3 | 27.4 | 1.0 | 0.0 |
