## Supplementary Figures for "Single-Nucleus Transcriptomics of Archival Osteosarcoma Reveals Conserved Cell States and Genomic Alterations"

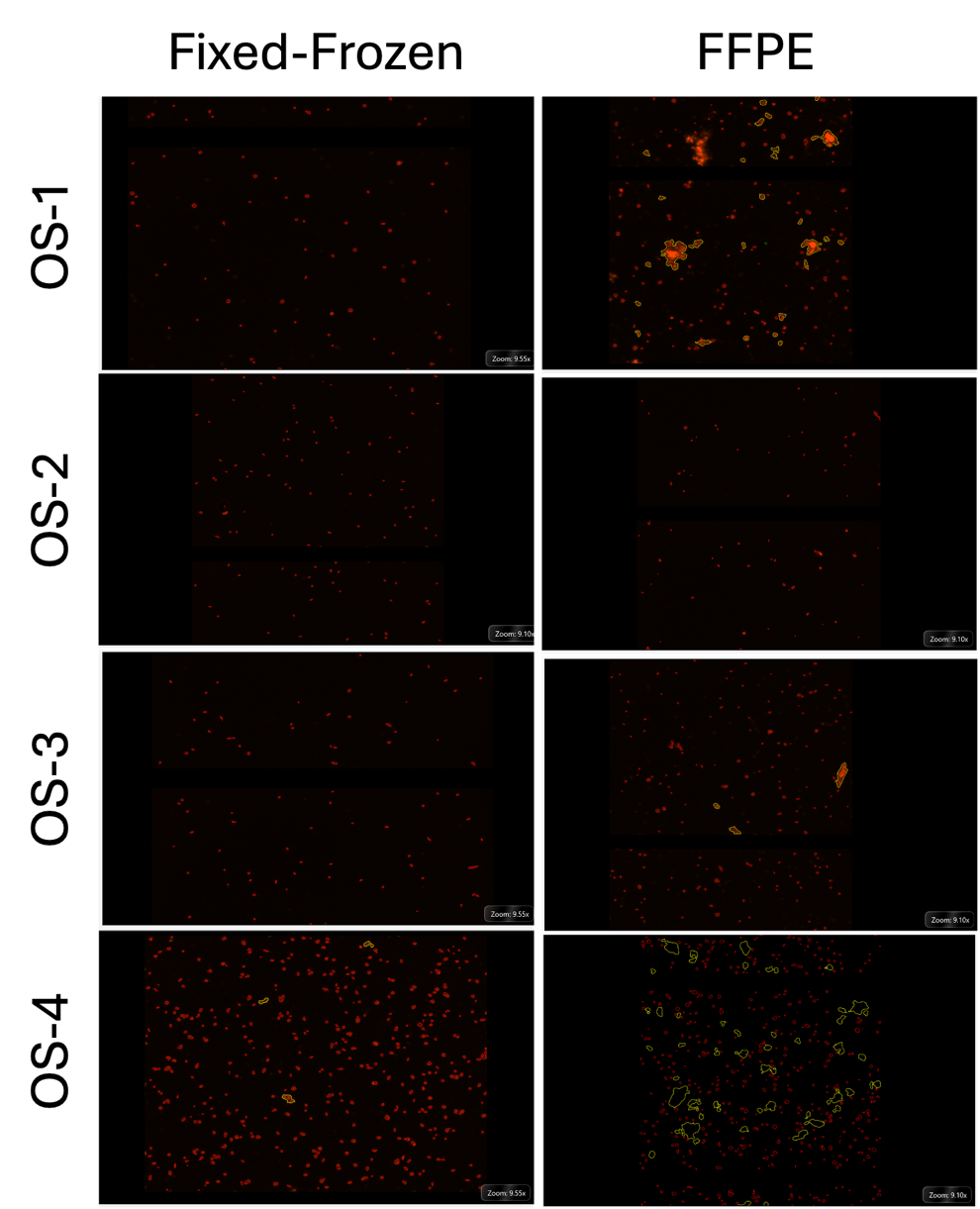

**Figure S1: quality assessment and integrative analysis of matched frozen and FFPE osteosarcoma snRNA-seq datasets.** Cellometer K2 fluorescence imaging with propidium iodide was used to assess cell/nuclei counts and sample quality before library preparation. Representative analyses demonstrated that FFPE samples contained more debris than matched Fixed-Frozen samples yet still yielded sufficient material for downstream FRP.

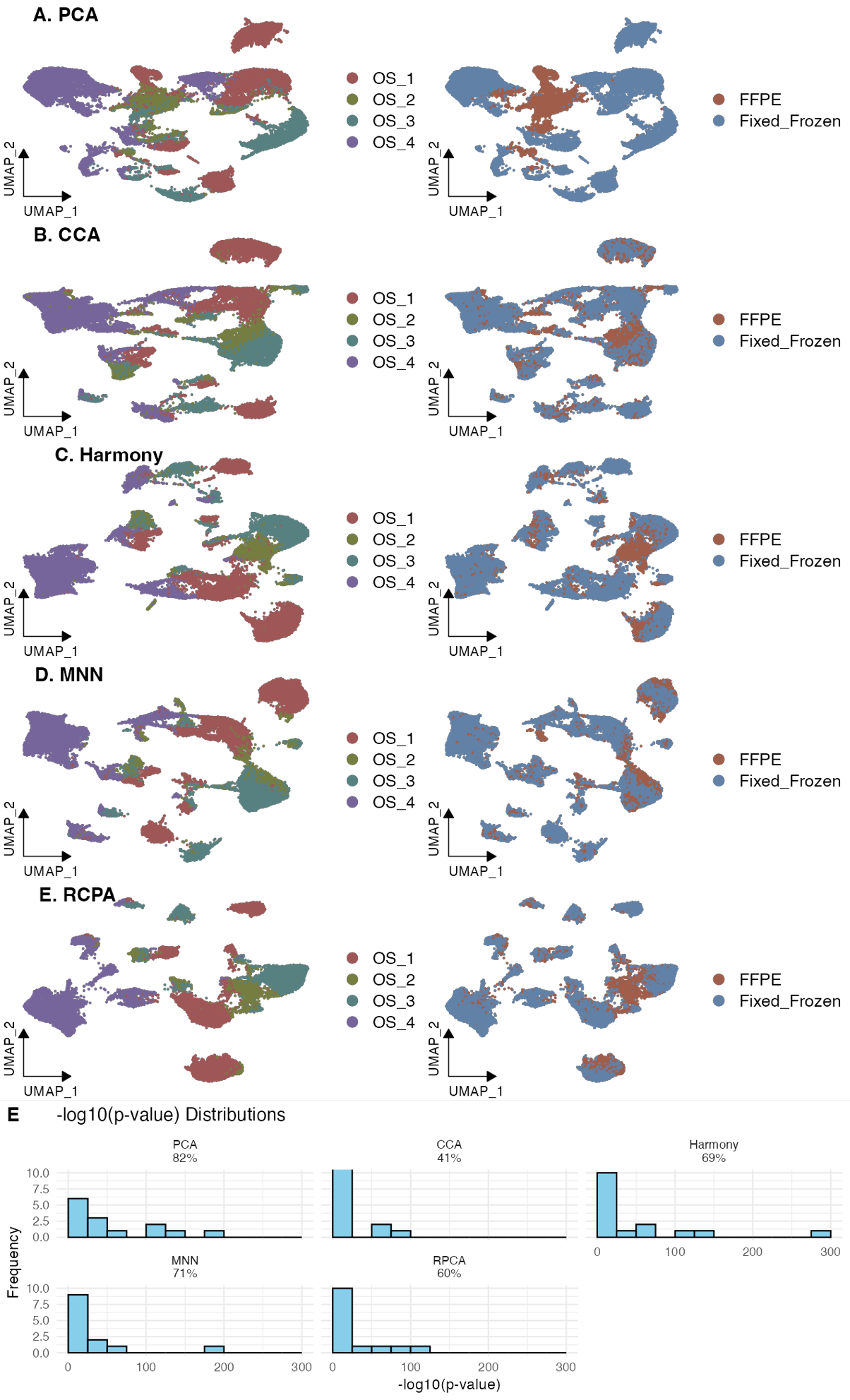

**Figure S2. Benchmarking batch-correction methods for integration of matched Fixed-Frozen and FFPE osteosarcoma FRP datasets.** (A-E) UMAP visualizations following data integration using different dimensional reduction and batch-correction approaches: (A) PCA, (B) CCA, (C) Harmony, (D) MNN, and (E) RPCA. The extent of mixing between matched Fixed-Frozen and FFPE samples was assessed to evaluate the extent of batch effect removal. (F) Preservation of cluster composition between paired Fixed-Frozen and FFPE specimens was quantified by comparing the distribution of cells from each condition within individual clusters using Pearson’s chi-squared test. CCA produced the fewest clusters with significant condition bias (41%), indicating the most effective batch correction, followed by RPCA (60%), Harmony (68%), MNN (71%), and PCA (82%).

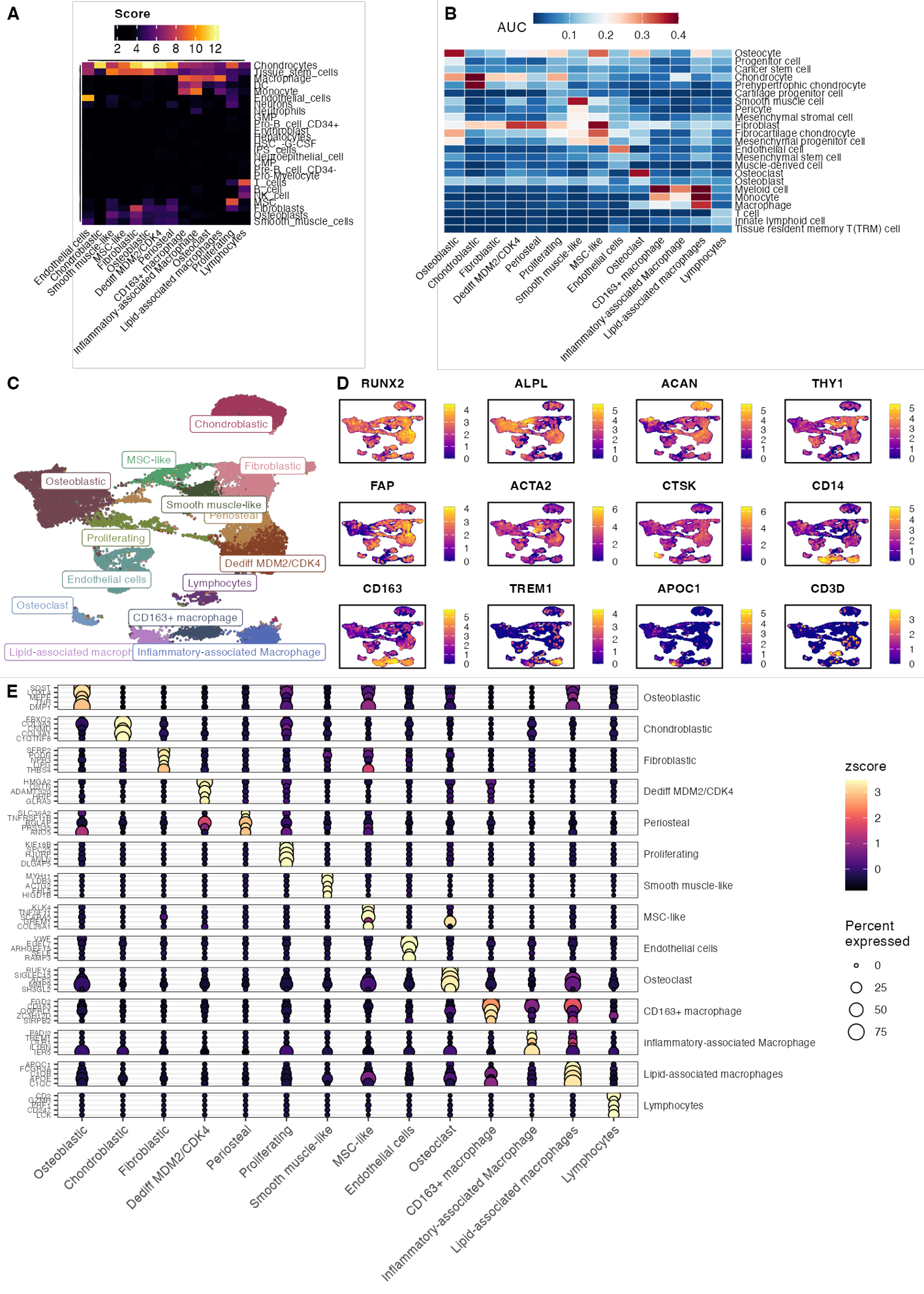

**Figure S3. Annotation and validation of cell annotation in integrated osteosarcoma FRP datasets.** (A) Heatmap of SingleR annotation scores generated using the Human Primary Cell Atlas (HPCA) reference dataset to assess cluster identity. (B) AUCell enrichment scores for cell type-specific gene signatures derived from the CellMarker 2.0 database, restricted to lineages relevant to osteosarcoma, including osteoblastic and chondroblastic cell types. (C) UMAP projection of integrated cells colored by the final curated cell type annotations. (D) Expression patterns of representative marker genes supporting cell type assignments are displayed on UMAP projections. (E) The top five differentially expressed genes for each cluster highlight transcriptional features that distinguish the identified cell populations.

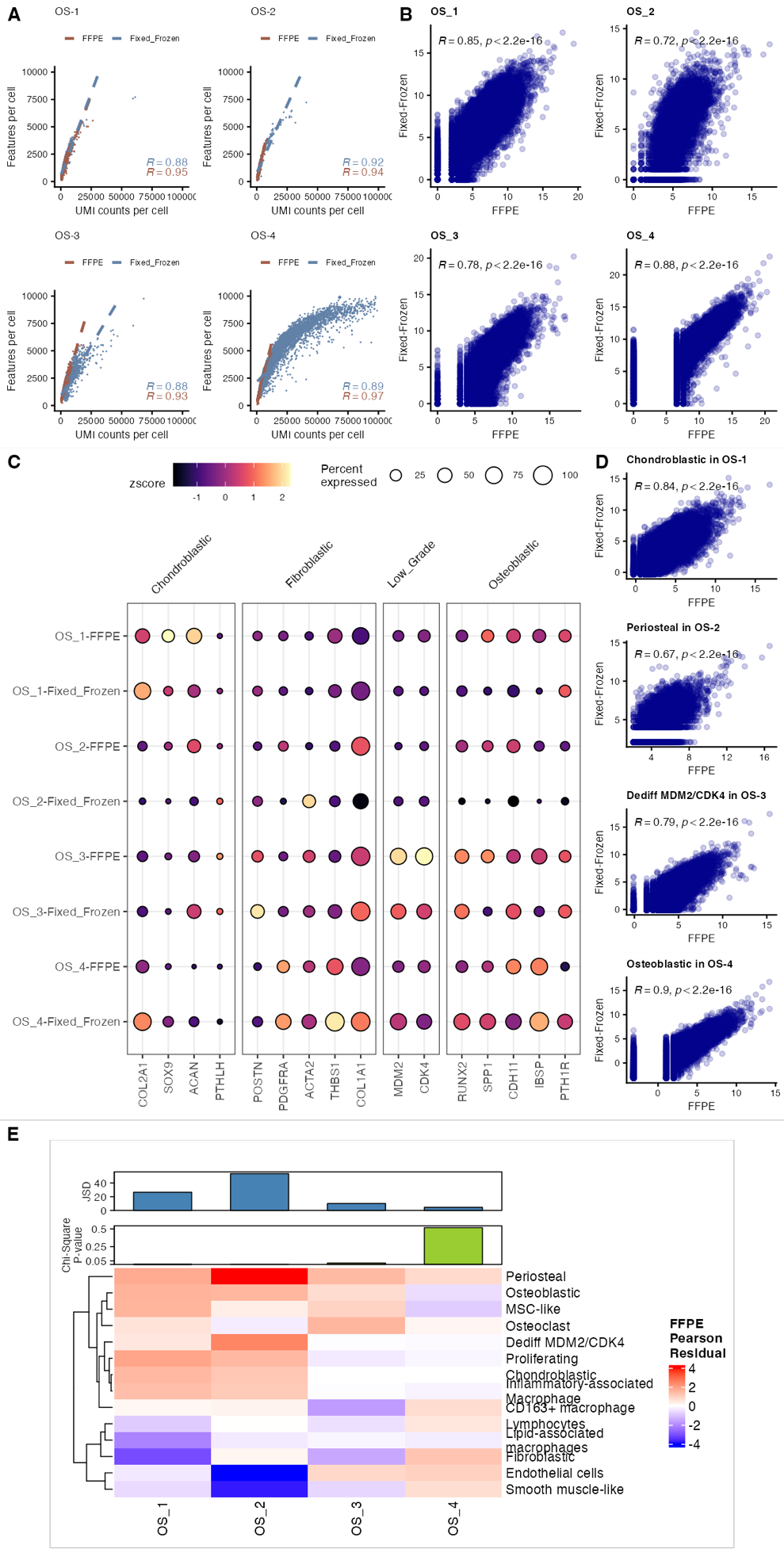

**Figure S4. Concordance between Fixed-Frozen and FFPE FRP data.** (A) All four osteosarcoma pairs had high correlation between features per cell and UMI counts per cell, regardless of tissue preservation method. (B) Bulk Fixed-Frozen and FFPE transcriptomes were well-correlated. (C) Expression of key lineage markers was observed in respective osteosarcoma data regardless of preservation method. (D) Cluster-level transcriptomes exhibited strong correlations between matched Fixed-Frozen and FFPE samples across chondroblastic cells (OS-1), periosteal cells (OS-2), dedifferentiated MDM2/CDK4-amplified cells (OS-3), and osteoblastic cells (OS-4), supporting the preservation of cell-state-specific transcriptional programs in FFPE-derived data. (E) Heatmap depicting results from JSD and chi-squared analysis of cell type proportions between matched osteosarcoma FFPE and Fixed-Frozen pairs.

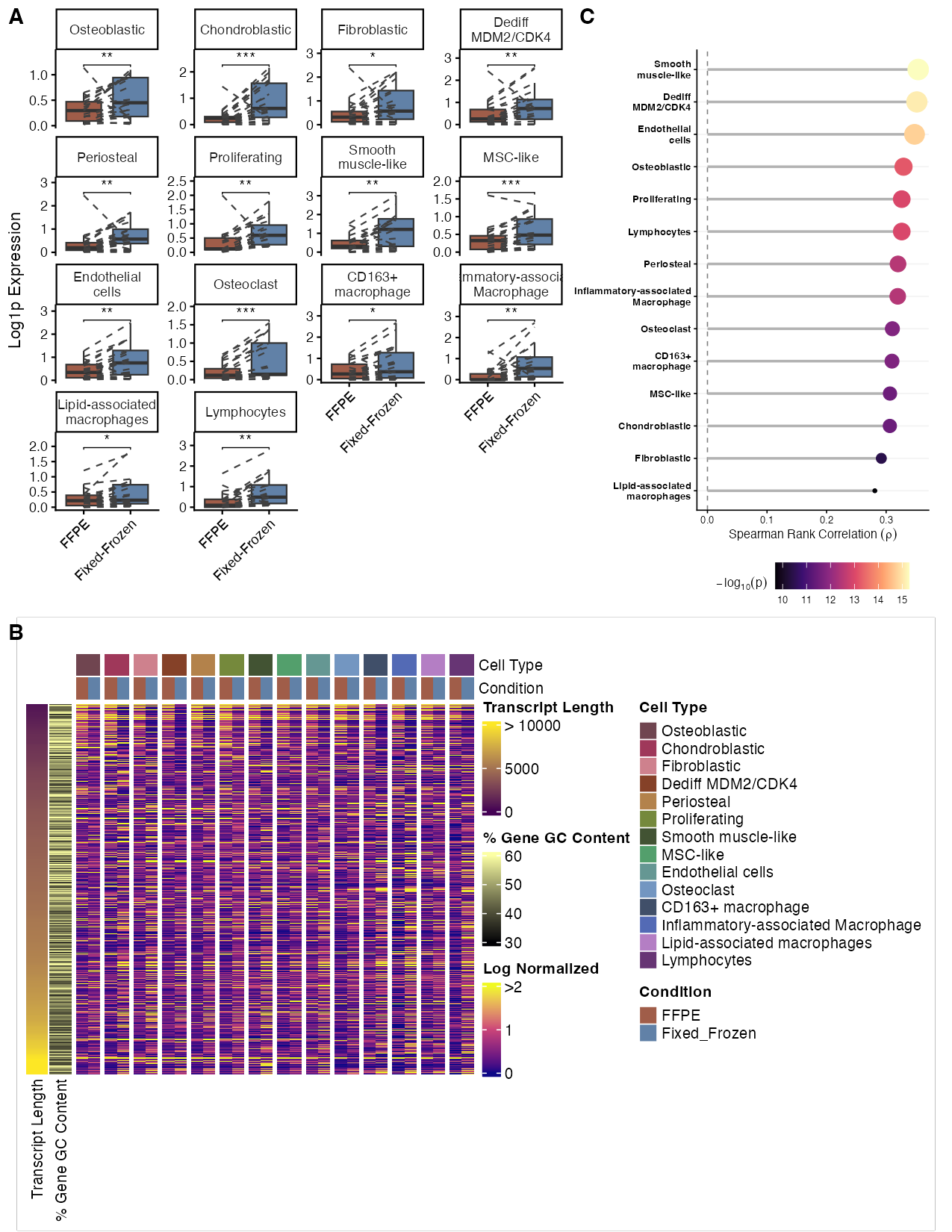

**Figure S5. Association of transcript length drop-out in FFPE FRP data.** (A) Expression of transcripts longer than 10 kb was significantly enriched in Fixed-Frozen FRP samples across multiple cell populations (paired Wilcoxon signed-rank test). (B) Heatmap of differentially enriched marker genes between Fixed-Frozen and FFPE samples, annotated by transcript length and GC content. Longer transcript lengths generally characterized genes enriched in Fixed-Frozen samples, whereas genes enriched in FFPE samples tended to have shorter transcripts. (C) Spearman correlation analysis revealed a positive association between transcript length and differential expression between Fixed-Frozen and FFPE datasets across cell types.

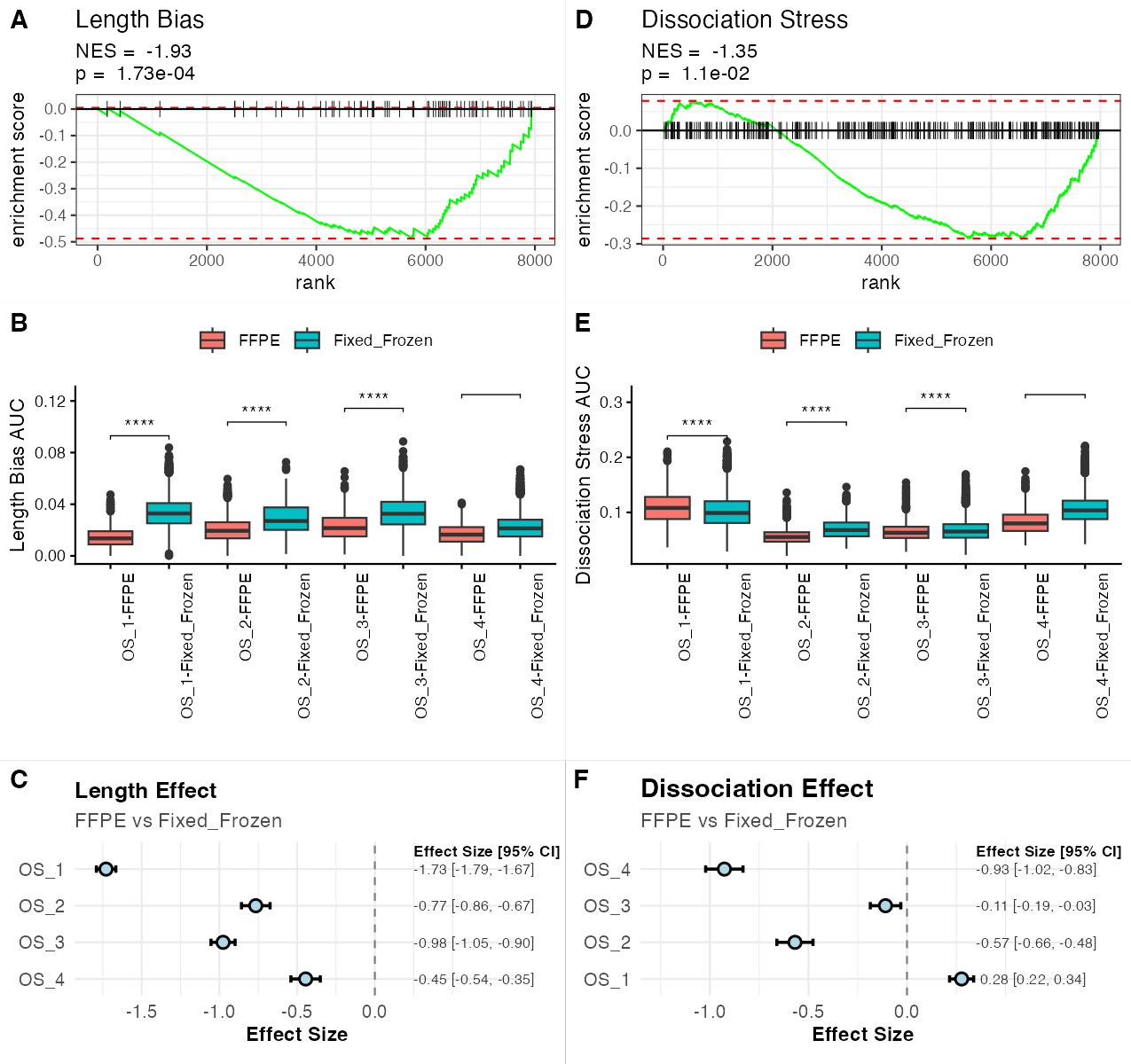

**Figure S6. FFPE FRP data exhibited reduced transcript length and dissociation stress biases compared to matched Fixed-Frozen.** (A) Gene set enrichment analysis (GSEA) of the top 200 longest transcripts showed negative enrichment in the FFPE data. (B) Comparison of AUC scores for each osteosarcoma pair showed a significant increase in Length Bias AUC scores in Fixed-Frozen samples for OS-1, OS-2, and OS-3 (Student's t-test with Benjamini-Hochberg correction). (C) Cohen's *d* effect size analysis showed a consistent negative effect in FFPE samples, indicating reduced representation of long transcripts relative to Fixed-Frozen samples. (D) GSEA of the dissociation stress gene set also showed negative enrichment in the matched FFPE samples for OS-1, OS-2, and OS-3 (Student's *t*-test with Benjamini-Hochberg correction). (F) Cohen's *d* effect size analysis confirmed a negative effect in FFPE samples, consistent with reduced dissociation stress compared with Fixed-Frozen samples.

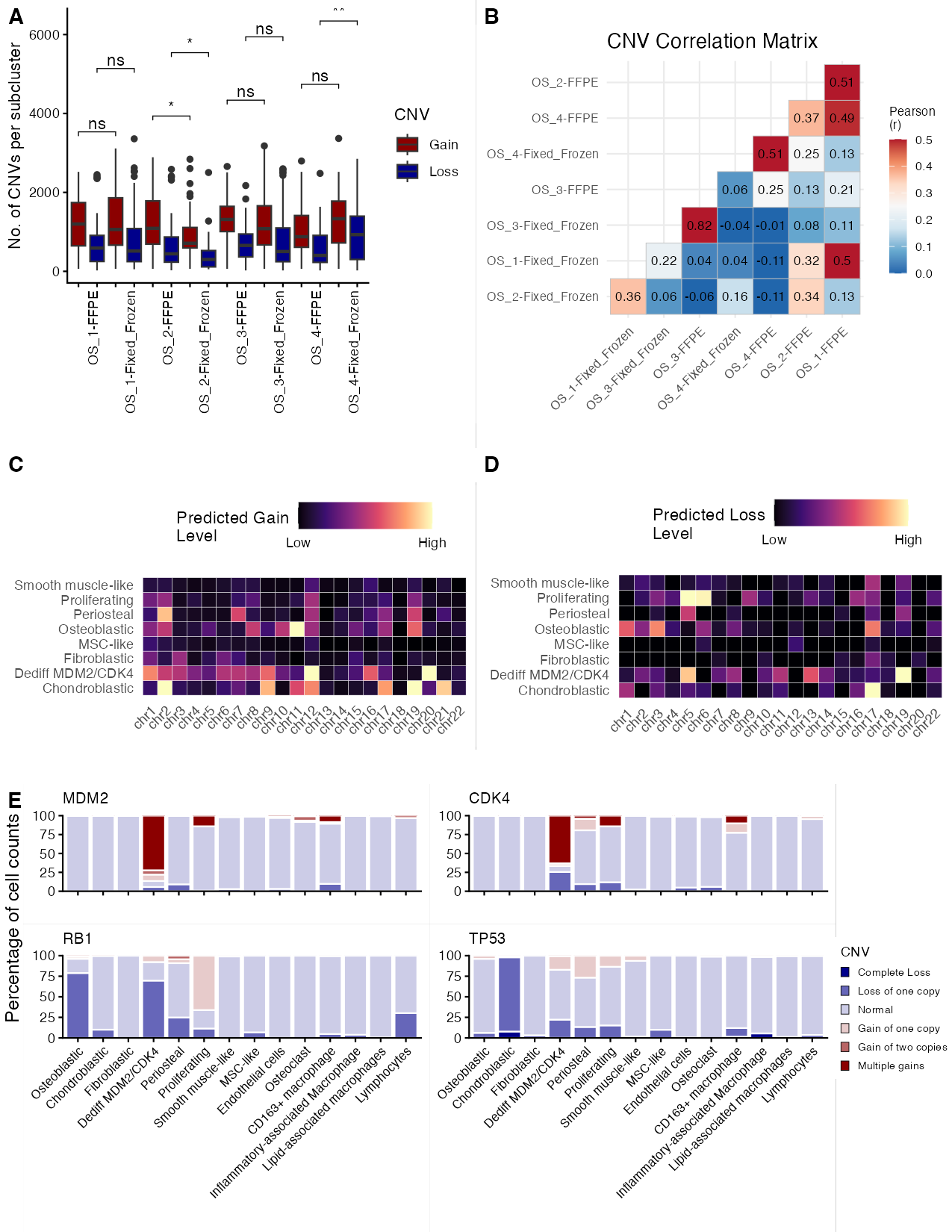

**Figure S7. Predicted copy number variation remained stable between the matched FFPE and Fixed_Frozen datasets.** (A) The number of CNVs per subcluster identified by inferCNV was not significantly different between the matched FFPE and Fixed_Frozen pairs except for OS-2 and OS-4. OS-2 showed marked differences in cell-type proportions, which could bias inferCNV predictions. (B) Correlation of CNV score between matched pairs showed high concordance in OS-3, which featured amplification in Chromosome 12q. Positive correlations were also observed in the remaining matched pairs, although to a lesser extent (C-D) Aggregate CNV analysis of malignant cell populations revealed recurrent copy-number gains most frequently affecting chromosomes 12, 2, 19, 1, and 17 (C), and recurrent copy-number losses most frequently affecting chromosomes 17, 19, 5, 3, and 6 (D). (E) Gene-level CNV profiles recapitulated known osteosarcoma genomic alterations, including recurrent losses of RB1 and TP53 across multiple malignant populations and amplification of MDM2 and CDK4 in the dedifferentiated MDM2/CDK4-amplified population derived from OS-3.

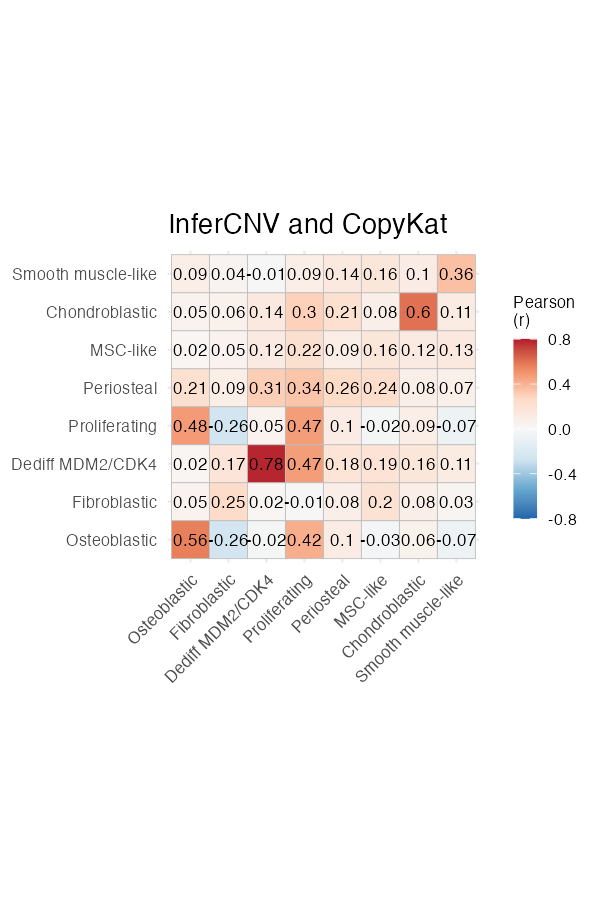

**Figure S8. Concordance between inferCNV and CopyKAT predictions across osteosarcoma cell populations.** Pairwise correlation analysis comparing copy-number alteration profiles inferred by inferCNV and CopyKAT showed positive agreement across malignant cell populations. The highest concordance was observed in the dedifferentiated MDM2/CDK4-amplified cluster (r = 0.78), consistent with the prominent chromosome 12q amplification detected by both methods. Additional malignant populations, including osteoblastic (r = 0.56) and chondroblastic (r = 0.60) cells, also showed positive correlation. In contrast, stromal and immune cell populations exhibited weak or near-zero correlations, reflecting the absence of substantial CNVs in non-malignant cells.

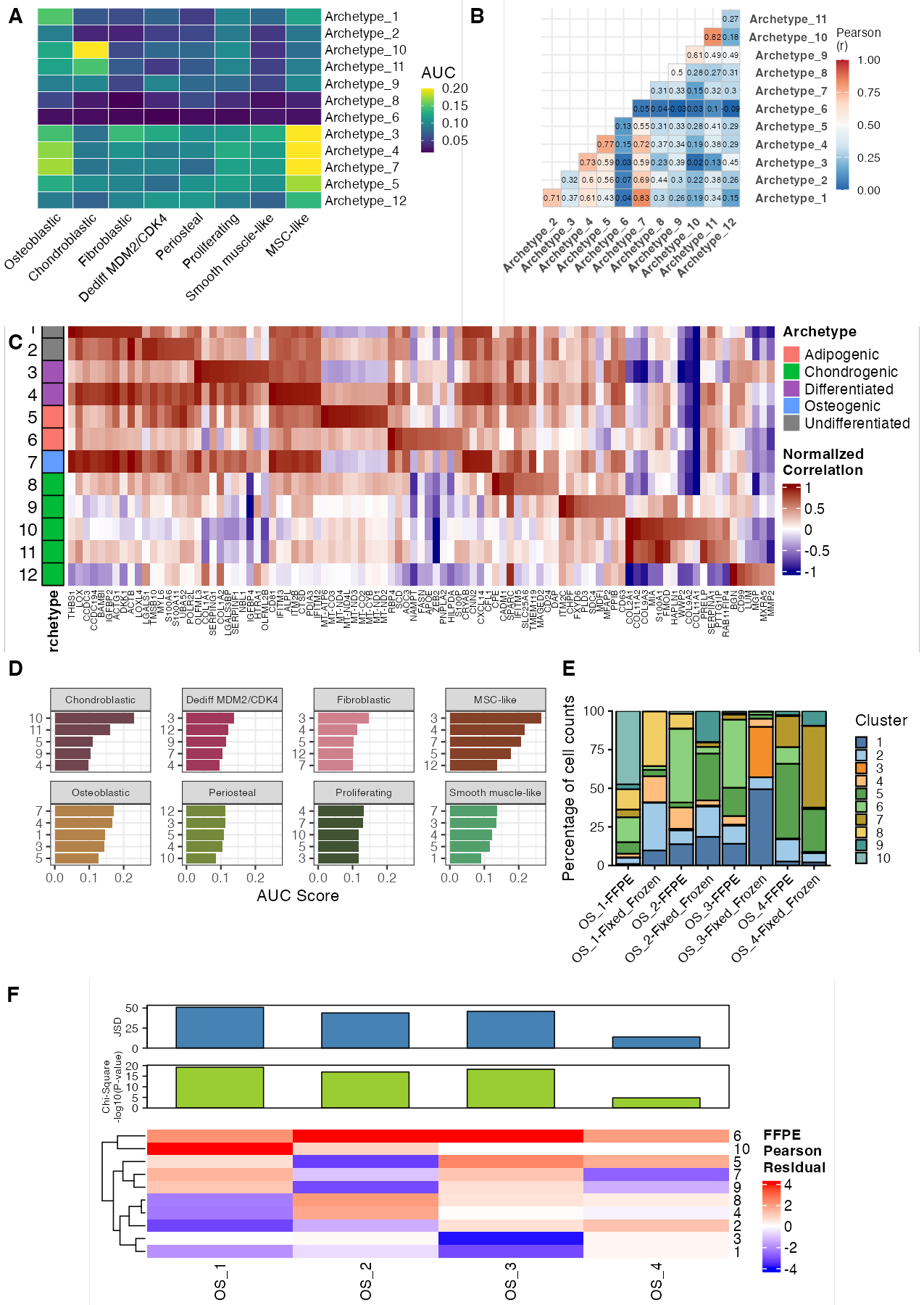

**Figure S9. Archetype analysis reveals lineage and differentiation programs in osteosarcoma.** (A) AUCell scores for 12 archetypes derived from non-negative matrix factorization (NMF) of mesenchymal stem cells (MSCs) undergoing adipogenic, osteogenic, or chondrogenic differentiation for each cell. (B) Archetype AUC score correlation analysis revealed coordinated and mutually exclusive relationships among archetypes. (C) Gene correlates in the osteosarcoma FRP data set demonstrated differentiation and lineage markers associated with each archetype. (D) AUC scores of the top 5 archetypes in each cell type annotation. (E) Distribution of archetype-defined clusters across matched fixed-frozen and FFPE osteosarcoma samples. Similar cluster proportions between preservation methods demonstrate reproducible identification of differentiation states in paired datasets. (F) Heatmap depicting results from JSD and chi-squared analysis of AUC cluster proportions between matched osteosarcoma FFPE and Fixed-Frozen pairs. Clusters 6, 10, and 5 may be enriched by FFPE.
